# Fluoride Exporter (FEX) is a fluoride-selective ion channel operating at both plasma membrane and tonoplast in Arabidopsis thaliana

**DOI:** 10.64898/2026.12.22.775781

**Authors:** Antonella Gradogna, Anna Boccaccio, Cristiana Picco, Tina Peiter-Volk, Edgar Peiter, Joachim Scholz-Starke

**Author notes:** To whom correspondence should be addressed: Joachim Scholz-Starke, Institute of Biophysics, Consiglio Nazionale delle Ricerche, Via De Marini 16, 16149 Genova, Italy.

## Abstract

- Fluoride is ubiquitously present in the environment and poses a constant threat to metabolism in all organisms. Like unicellular eukaryotes, plants rely on fluoride exporter (FEX) proteins for fluoride extrusion and tolerance.
- Here, we used patch-clamp electrophysiology to demonstrate dual activity of AtFEX from *Arabidopsis thaliana* at the vacuolar and plasma membranes.
- Whole-cell fluoride currents were detected in Arabidopsis mesophyll protoplasts and in *AtFEX*-expressing HEK293 cells. In isolated vacuoles, we discovered novel fluoride currents activating preferentially at negative membrane potentials, whose amplitudes differed significantly between mesophyllic and epidermal vacuoles. Both plasma membrane- and tonoplast-derived currents were strongly reduced in *fex* gene deletion plants. Anion exchange and reversal voltage measurements supported the view of a highly fluoride-selective ion channel. Analysis of the apparent voltage dependence suggested that AtFEX is active in the physiological range of membrane voltages of both PM and tonoplast and is poised for fluoride extrusion out of the cytosol.
- This study establishes AtFEX as a major fluoride-extruding system, active both at the PM towards the apoplast, possibly for tissue- and plant-level distribution, and at the tonoplast towards the vacuolar lumen for long-term sequestration.

## INTRODUCTION

The fluoride ion, the smallest and most electronegative member of the halide series, has unique chemical properties and is harmful to cellular metabolism, principally by interfering with essential enzyme activities and calcium signaling (Weinstein & Davison, 2004; Banerjee & Roychoudhury, 2019). Fluoride entry and deleterious accumulation within cells is facilitated by formation of the weak acid HF (pK_a_ = 3.4) under acidic conditions. HF readily passes the membrane and, under the neutral pH conditions of the cytosol, dissociates into H^+^ and F^-^, which is trapped inside the cell (Ji *et al*., 2014). Because of its ubiquitous and relatively abundant presence in the environment, many organisms have evolved efficient fluoride export strategies to keep the cytosolic concentration below toxic levels. Two classes of phylogenetically unrelated membrane proteins have been identified as plasma-membrane localized fluoride exporters. CLC^F^ proteins from the CLC superfamily of anion transporters work as secondary active F^-^/H^+^ antiporters and are exclusive to prokaryotes (Stockbridge *et al*., 2012). Instead, Fluc (<u>Flu</u>oride <u>c</u>hannel) proteins form passive fluoride-selective ion channels (Stockbridge *et al*., 2013), which are widespread among bacteria, archaea and many eukaryotic groups (most prominently in fungi and plants), where they take the name of FEX, for <u>F</u>luoride <u>EX</u>porters (Li *et al*., 2013). Structurally, FEX fluoride channels have an inverted repeat architecture composed of two homologous four-TM-helix domains arranged in opposite orientations within a single polypeptide. While in dimeric Fluc channels each of these two independent homologous domains forms a fluoride permeation pathway of its own (Stockbridge *et al*., 2013; Last *et al*., 2016), FEX channels instead are merely “single-barreled” due to evolutionary gene drift leading to the degradation of the second pore (Berbasova *et al*., 2017; Kang *et al*., 2025). Solved structures furthermore show a cation buried at the dimer interface (Stockbridge *et al*., 2015; Kang *et al*., 2025), which appears to have a purely structural role in Fluc channels, but is proposed to have a regulatory one in FEX channels (Kang *et al*., 2025, 2026): the monovalent cation binding site is solvent-accessible from the electronegative external vestibule, thus allowing exchange, and FEX protein reconstituted in proteoliposomes was differentially affected by activating sodium (and to a lesser extent potassium) and activity-disrupting lithium ions.

First direct evidence for an export function was provided by three fungal *FEX* deletion strains (*Saccharomyces cerevisiae*, *Neurospora crassa*, *Candida albicans*) which accumulated fluoride in excess of the externally applied fluoride concentration (Li *et al*., 2013). All mutant strains were hypersensitive to external fluoride, especially in acidic conditions (Li *et al*., 2013). Patch-clamp recordings on baker’s yeast cells (*Saccharomyces cerevisiae*) demonstrated contemporary expression of two homologous FEX proteins at the plasma membrane. Whole-cell currents were compatible with fluoride efflux activity showing a high preference for fluoride over chloride, and an estimation of ion turnover rates suggested that currents were mediated by ion channel activity (Smith *et al*., 2015).

Similarly, plant FEX homologues were convincingly shown to work as fluoride exporters. Expression of *FEX* cDNAs from *Arabidopsis thaliana*, *Camellia sinensis* (tea plant) and several other plant species rescued the fluoride sensitivity of the baker’s yeast *fex* deletion strain (Berbasova *et al*., 2017; Song *et al*., 2020; Tausta *et al*., 2021). *In vitro* assays with proteoliposomes containing purified and reconstituted FEX proteins demonstrated rapid efflux of fluoride, but not chloride, for AtFEX and CsFEX from *Arabidopsis thaliana* and *Camellia sinensis*, respectively (Tausta *et al*., 2021; Kang *et al*., 2025). Finally, planar bilayer electrophysiology with the same proteins confirmed that plant FEX proteins act as electro-diffusive channels with a small unitary single channel conductance of about 2.5 picosiemens (Kang *et al*., 2025). Electrophysiological recordings of plant FEX activity in its native membrane environment have not been reported yet. Consistently with a fluoride exporter function, fluorescently labeled CsFEX proteins have been localized at the plasma membrane of *Arabidopsis thaliana* mesophyll protoplasts, root cells as well as in baker’s yeast cells (Zhu *et al*., 2019; Song *et al*., 2020).

Similar to the observations in fungal species (Li *et al*., 2013), *FEX* expression acts as a major fluoride defense mechanism also in plants. Knockout mutations in the *AtFEX* gene rendered Arabidopsis plants hypersensitive to low fluoride concentrations in the growth medium (Song *et al*., 2020; Tausta *et al*., 2021). *Vice versa*, *AtFEX* overexpression not only complemented this fluoride-sensitive phenotype, but enhanced fresh weight and root length compared to wild-type plants (Tausta *et al*., 2021). Also, *CsFEX* overexpression complemented the phenotype of Arabidopsis *fex* mutants (Song *et al*., 2020) and enhanced germination rates and post-germination growth of transgenic Arabidopsis wild-type plants exposed to millimolar fluoride concentrations (Zhu *et al*., 2019).

The tea plant *Camellia sinensis* is known for its ability to accumulate large amounts of fluoride, predominantly in older leaves (Xie *et al*., 2001; Gao *et al*., 2014). In studies on isolated leaf protoplasts, 98% of the cellular fluoride was recovered from the vacuole-rich fraction (Gao *et al*., 2014). Therefore, it has been hypothesized that sequestration in the vacuolar compartment may be a major fluoride detoxification mechanism in hyperaccumulating tea plants and possibly also in non-hyperaccumulating plant species (Gao *et al*., 2014; Zhu *et al*., 2019; Tausta *et al*., 2024). After transfer from the cytosol to the vacuolar lumen, fluoride may be bound by Ca^2+^ (or other cations) to form insoluble CaF_2_ complexes for long-term storage. The identity of the hypothesized transport system shuttling fluoride across the vacuolar membrane has not been resolved yet.

Here, we answer open questions regarding the fluoride tolerance mechanisms in plants by showing that AtFEX is dual-targeted, working not only at the plasma membrane, but notably also at the vacuolar membrane. Detailed patch-clamp recordings on isolated Arabidopsis vacuoles revealed important new AtFEX features like its fluoride concentration dependence, channel blocker profile and a previously unrecognized voltage dependence.

## MATERIALS AND METHODS

### Plant material and growth conditions

Experiments were performed on plants of *Arabidopsis thaliana* Columbia-0 (Col-0), the anion/ proton antiporter mutant *clc-a* (De Angeli *et al*., 2006) and the *fex* knock-out mutant generated previously using CRISPR/Cas9 technology (Tausta *et al*., 2021), which was renamed as *fex-4* here. A new *fex* knock-out mutant line carrying a T-DNA insertion (SALK_040060) was identified by PCR analyses and named *fex-5*. Plants were grown in a growth chamber at 22°C and 8-h light/16-h dark regime, either on soil or solid ½ Murashige-Skoog (MS) medium. Unripe tomato fruit (*Solanum lycopersicum*, variety mini Plum/ Piccadilly) was obtained from a local market in Genoa.

### Identification of a fex T-DNA insertional knockout line and analysis of AtFEX expression

The Arabidopsis T-DNA insertion mutant line SALK_0400670 (*fex-5*) of the SALK collection (Alonso *et al*., 2003) was supplied by the Nottingham Arabidopsis Stock Centre. For genotyping, stratified seeds were grown on ½ MS agar plates for two weeks as described below. For obtaining seeds, seedlings were transferred to nutrient solution (Peiter *et al*., 2007) and grown hydroponically to maturity. Homozygous plants were identified by PCR using gene-specific primers and the SALK_LB primer as listed in **Supporting Information Table S1**. For identification of *FEX* expression, RNA was isolated from 6-week-old hydroponically-grown plants or mesophyll protoplasts isolated from 4-week-old soil-grown plants. Protoplasts were isolated as described (Peiter *et al*., 2007). Reverse transcription into cDNA was performed using M-MLV reverse transcriptase and (dN)_6_ primer. A PCR was performed on the cDNA using gene-specific primers (**Supporting Information Table S1**). Amplification of *Actin2* (*ACT2*; At3g18780) served as an internal control.

### Plant growth assays

Seeds of wildtype and mutant lines were sterilized in 70% (v/v) ethanol for 1 min and 30% (v/v) bleach for 5 min, and rinsed 5 times with sterile water. Seeds were stratified for 3 days at 4°C in darkness. For testing the growth of plants under F toxicity, stratified seeds were sown on solid ½ MS medium including B5 vitamins (M0231, Duchefa Biochemie, Haarlem, the Netherlands), containing no or 1 mM NaF, 8 g L^-1^ agar (Phyto Agar P1003, Duchefa Biochemie), and 5 g L^-1^ sucrose, adjusted to pH 5.8 with KOH. Plants were cultured for 16 days in a growth cabinet (PGCFLEX, Conviron, Winnipeg, Canada) set to 22°C day and 18°C night temperature and 16 h light period with a light intensity of 150 mmol m^-2^ s^-1^ photons. For root length measurements, plates were scanned using a Perfection V750 Pro scanner (Epson), and primary root length of seedlings was determined by a ruler. The fresh weight of seedlings was determined at the end of the experiment.

### HEK293 cell culture and AtFEX transfection

For transient expression in HEK293 cells, the *AtFEX* ORF was PCR-amplified using the oligonucleotide combination FEX-5Eco/ FEX-3Eco and pEarley-YFP-FEX plasmid DNA (Tausta *et al*., 2021) as template. The *AtFEX* PCR product was inserted into EcoRI-digested pFROG expression vector (Vu *et al*., 1991).

Human embryonic kidney (HEK293) cells were cultured in DMEM medium supplemented with 10% fetal bovine serum. Transient transfection was done using 300 ng *AtFEX* and 40 ng *CD8* plasmid DNA (Jurman *et al*., 1994) and Effectene reagent according to the manufacturer’s instructions (Qiagen, Milan, Italy). Transfected HEK293 cells were identified through surface binding of Dynabeads^TM^ CD8 coated with anti-CD8 monoclonal antibody (Thermo Fisher Scientific, Milan, Italy).

### Patch-clamp recordings and data analysis

Patch-clamp experiments were performed in the whole-cell or whole-vacuole configuration using EPC-7 (HEKA Elektronik, Lambrecht, Germany) or Axopatch 200A (Molecular Devices, Sunnyvale, USA) patch-clamp amplifiers. Patch pipettes were pulled from thin-walled borosilicate glass (Clark Electrochemical Instruments, Pangbourne, Reading, UK). The bath solution was exchanged by means of a gravity-driven perfusion system coupled to a peristaltic pump.

For protoplast isolation, mesophyll tissue was enzymatically digested for 45 min, lower epidermal strips for 1 hour at 23°C. The enzyme solution contained 0.5% (w/v) cellulase R-10, 0.05% (w/v) pectolyase Y-23, 1 mM CaCl_2_, 500 mM D-sorbitol, 10 mM 2-(N-morpholino)ethanesulfonic acid (MES), pH 5.3. Protoplasts were washed twice and maintained in a solution containing 125 mM CaCl_2_, 154 mM NaCl, 5 mM KCl, 2 mM MES, pH 5.6.

For patch-clamp recordings on mesophyll protoplasts, the bath solution contained (in mM): 10 potassium glutamate, 20 calcium gluconate, 3 MgSO_4_, 10 MES, adjusted to pH 5.5 (with Tris) and 570 mOsm (with D-sorbitol). The pipette solution containing 20 mM fluoride was obtained by mixing adequate amounts of MES-based solution (in mM: 100 MES, 63 BTP, 2 ethyleneglycol-bis(2-aminoethylether)-N,N,N0,N0-tetraacetic acid (EGTA), 3 MgCl_2_, pH 7.2 and adjusted to 510 mOsm with D-sorbitol) and fluoride-based solution (in mM: 100 HF, 71 BTP, 2 EGTA, 3 MgCl_2_, pH 7.2 and adjusted to 490 mOsm with D-sorbitol).

For patch-clamp recordings on HEK293 cells, the bath solution contained (in mM): 145 NaCl, 5 KCl, 1 MgCl_2_, 1 CaCl_2_, 10 HEPES, adjusted to pH 7.3. The pipette solutions containing 20 or 100 mM fluoride were obtained by mixing adequate amounts of gluconate-based solution (in mM: 130 potassium gluconate, 5 EGTA, 3 MgCl_2_, 10 HEPES, adjusted to pH 7.3) and fluoride-based solution (in mM: 130 potassium fluoride, 5 EGTA, 3 MgCl_2_, 10 HEPES, adjusted to pH 7.3).

Vacuoles were freshly released from Arabidopsis protoplasts in the recording chamber by bath perfusion of release solution containing (in mM) 100 malic acid, 155 1,3-bis(tris(hydroxymethyl)methylamino)propane (BTP), 5 EGTA, 3 MgCl_2_, pH 7.5, adjusted to 450 mOsm with D-sorbitol. Tomato vacuoles were released by incubating thin fruit slices in release solution for 5-10 minutes and allowed to settle on the bottom of the recording chamber.

For patch-clamp recordings on plant vacuoles, the standard pipette solution contained (in mM): 100 KCl, 3 MgSO_4_, 10 MES, adjusted to pH 5.5 (with KOH) and 470 mOsm (with D-sorbitol). Glutamate-based bath solution contained (in mM): 100 potassium glutamate, 2 EGTA, 3 MgSO_4_, 10 HEPES, adjusted to pH 7.2 (with KOH) and 490 mOsm (with D-sorbitol), and served to determine vacuolar background currents in the absence of fluoride, since the large glutamate anion did not evoke measurable membrane currents. In fluoride-based bath solution, K-glutamate was substituted with equimolar potassium fluoride. Glutamate-based and fluoride-based bath solutions were then mixed at corresponding ratios to reach the desired fluoride concentration in the bath solution, while keeping the total potassium concentration constant. These solutions were standard for AtFEX current amplitude experiments, dose dependence and inhibitor studies.

In anion selectivity experiments, the pipette solution contained (in mM): 50 KF, 50 potassium glutamate, 2 EGTA, 3 MgSO_4_, 10 HEPES, adjusted to pH 7.2 (with KOH) and 470 mOsm (with D-sorbitol). Fluoride-containing bath solution was identical to the pipette solution. Alternative bath solutions contained (instead of fluoride) 50 mM potassium salt of the different test anions (glutamate, chloride, nitrate or iodide), with all other components unchanged.

In reversal potential shift experiments, bath solutions were prepared from MES-based solution (in mM: 100 MES, 63 BTP, 2 EGTA, 3 MgCl_2_, pH 7.2 and adjusted to 500 mOsm with D-sorbitol) and fluoride-based solution (in mM: 100 HF, 71 BTP, 2 EGTA, 3 MgCl_2_, pH 7.2 and 500 mOsm (with D-sorbitol), which were mixed at corresponding ratios to reach the desired fluoride concentrations at 1 mM or 10 mM. The 10 mM fluoride solution was also used as pipette solution.

For experiments on vacuolar cation sensitivity, N-methyl-glucosamine (NMDG)-based pipette solution contained (in mM): 100 HCl, 95 NMDG, 10 HEPES, 5 EGTA, pH 7.2, adjusted to 480 mOsm (with D-sorbitol). In alternative pipette solutions, NMDG-Cl was substituted by 100 mM LiCl, 100 mM KCl, 100 mM NaCl or 50 mM CaCl_2_, which maintained the chloride concentration constant. In the calcium-based solution, EGTA was omitted. Where indicated, 1 mM MgCl_2_ was added to suppress background currents.

For inhibitor studies, 4,4′-diisothiocyanostilbene-2,2′-disulfonic acid (DIDS) and 4′-isothiocyanostilbene-2,2′-disulfonic acid (SITS) were dissolved directly in bath solution, kept on ice in the dark and used only the same day. All other compounds were prepared as concentrated stock solutions and stored at -20°C. 9-anthracenecarboxylic acid (9-AC; 100 mM), niflumic acid (NFA; 100 mM), mefenamic acid (200 mM), flufenamic acid (100 mM), diphenylamine-2-carboxylic acid (DPC; 200 mM), 5-nitro-2-(3-phenylpropylamino)-benzoic acid (NPPB; 83 mM) and phenylarsine oxide (PAO; 100 mM) were dissolved in DMSO, whereas dithiothreitol (DTT; 1 M) in water.

### Patch-clamp data analysis

Data analysis was performed using custom-made procedures in Fitmaster software (HEKA Elektronik) and Igor Pro software (Wavemetrics, Lake Oswego, USA). Current amplitudes in voltage step protocols were determined by averaging current values in a 100-ms time window at the beginning of each voltage pulse. In ramp protocols, current amplitudes at -80 mV were averaged in a 25-ms time window immediately before the ramp segment. Net fluoride current amplitudes were determined by subtracting the background currents in glutamate-based bath solution from the currents recorded in the presence of fluoride. For group averages, current amplitudes were normalized to the membrane capacitance. Ranges of capacitance values were 14 to 25 pF for HEK293 cells, 7 to 24 pF for protoplasts and 11 to 50 pF for vacuoles. For fluoride dose-response analyses, current amplitudes recorded at different cytosolic fluoride concentrations were normalized to the value determined at 5 mM fluoride and fitted to the Michaelis-Menten equation

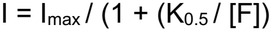

where I_max_ is the maximum current at saturating [F] and K_0.5_ represents [F] at the half-maximal current level.

For DIDS dose-response analyses, current amplitudes recorded at different [DIDS] were normalized to the amplitude determined in its absence and fitted to the Hill equation

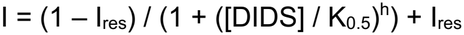

where I_res_ is the fraction of residual current at saturating [DIDS], K_0.5_ represents the half-inhibitory [DIDS] and h the Hill coefficient.

For analysis of the voltage dependence, current–voltage relationships were obtained by applying voltage ramps from -200 mV to +80 mV at two bath fluoride concentrations, 5 mM and 20 mM. Background currents recorded in glutamate-based bath solution were subtracted. I–V curves were fitted with an equation that considers a voltage-dependent modulation of the form

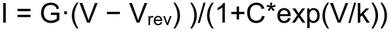

where G is the membrane conductance, V_rev_ the reversal potential, C a constant factor and k the slope factor. Data from the two ionic conditions were fitted simultaneously using a global fitting procedure in Igor Pro, with C and k shared between conditions, while G was obtained from the fit and V_rev_ was held fixed at a condition-specific value (+100 mV and +136 mV for 5 and 20 mM fluoride, respectively, obtained considering a pipette fluoride concentration of 0.1 mM).

## RESULTS

### Identification of a *fex* T-DNA insertion line

The *Arabidopsis thaliana* genome contains a single gene with homology to eukaryotic *Fluoride Exporter* genes (*AtFEX*; gene identifier At2g41705). Several loss-of-function alleles have been created using CRISPR/ Cas9 technology. The alleles *fex-1* and *fex-3* carry short or extended deletions, respectively, in the *FEX* coding sequence (Song *et al*., 2020). The allele created by Tausta *et al*. (2021) contains a single-base-pair insertion in the second exon leading to a frameshift and consequently a truncated protein (this allele is re-named *fex-4* here, for consistency). All corresponding lines were fluoride hypersensitive (Song *et al*., 2020; Tausta *et al*., 2021), demonstrating that AtFEX is a major fluoride tolerance factor in *Arabidopsis thaliana*.

Here, we identified a further *fex* loss-of-function allele, carrying a T-DNA insertion in exon 5 (**Figure 1a**). This allele was named *fex-5*. RT-PCR analyses identified *FEX* transcript in whole plants and in isolated mesophyll protoplasts of the Columbia-0 ecotype, but not in *fex-5* mutant plants (**Figure 1b**). In growth assays performed on standard agar medium (without added fluoride), *fex-5* was undistinguishable from Col-0 plants, while showing a severe growth impairment in the presence of 1 mM NaF in the medium (**Figure 1 c-d**), phenocopying the previously described *fex-4* mutant. The loss-of-function lines *fex-4* and *fex-5* were used throughout this study.

**Figure 1:**
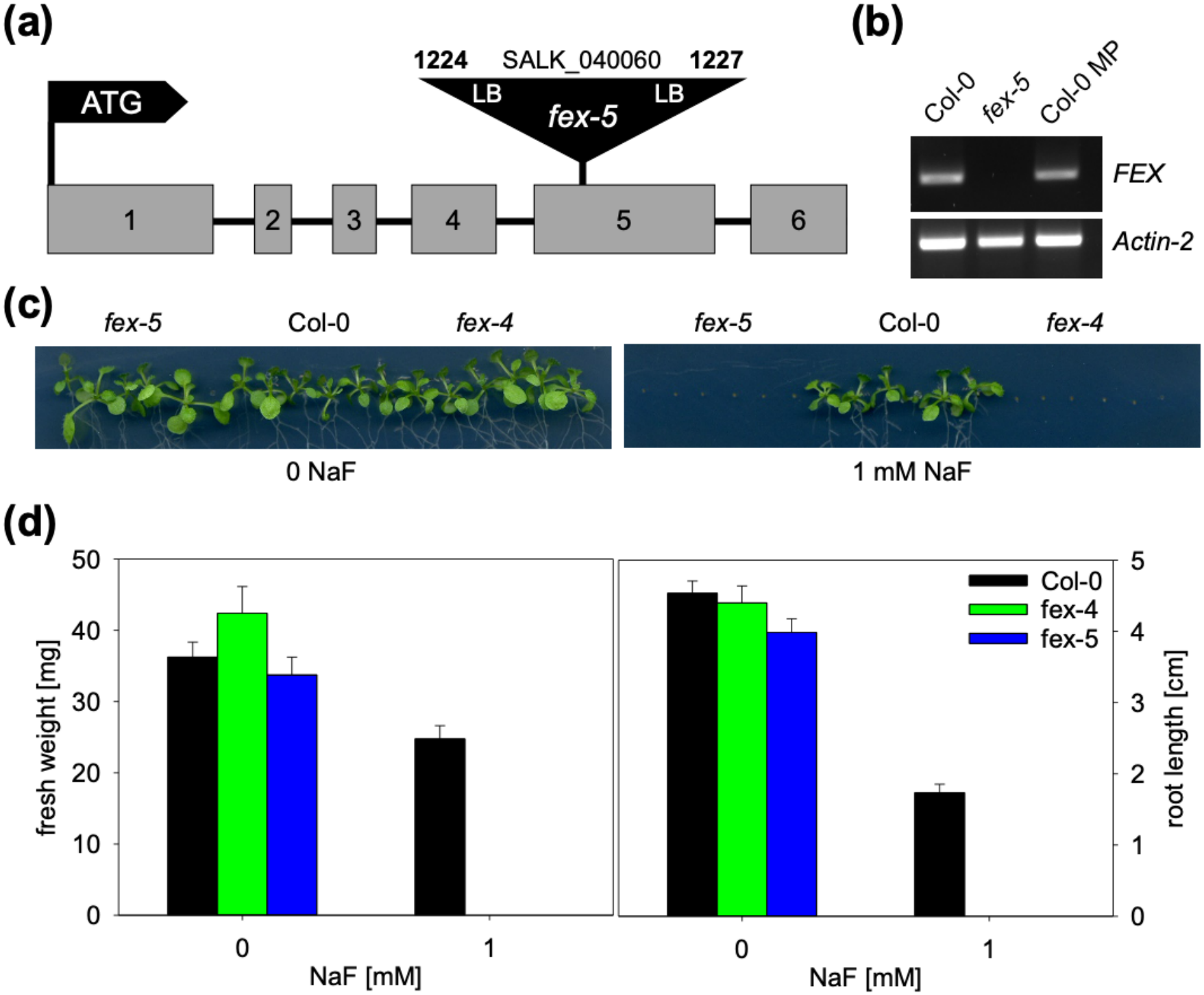
Molecular and phenotypical analysis of the *fex-5* T-DNA insertion line. **(a)** Position of the T-DNA insertion (SALK_0400670) within the exon-intron structure of the *AtFEX* gene. Grey boxes with numbers indicate exon regions, lines between boxes indicate introns. **(b)** RT-PCR analyses of *AtFEX* transcript in leaves of 6-week-old Col-0 and *fex-5* plants as well as in isolated Col-0 mesophyll protoplasts (Col-0 MP). *Actin-2* was used as control transcript. **(c)** Habitus of Col-0, *fex-4* and *fex-5* seedlings after 16 days of growth on agar medium containing 0 mM NaF (*left*) and 1 mM NaF (*right*). **(d)** Fresh weight (*left*) and root length (*right*) determined for Col-0, *fex-4* and *fex-5* seedlings, grown as in (c). Data columns represent mean ± se of 4 plates with 6 plants each. Fresh weight was determined per plate. The experiment was repeated twice with similar results.

### AtFEX mediates fluoride efflux in Arabidopsis mesophyll protoplasts

Based on the results of cell-type specific RT-PCR analyses (**Figure 1b**), we conducted patch-clamp recordings on isolated mesophyll protoplasts. To simulate the physiological transport direction (fluoride efflux out of the cytosol), the pipette solution was supplemented with 20 mM fluoride (**Figure 2a**, *top right*). Whole-cell currents were recorded for 10-15 minutes in response to repeated stimulation (in 10-s intervals) with a 200-ms voltage ramp ranging from -80 to +80 mV (**Figure 2a**, *top left*), until they stabilized after equilibration of the cell interior with the pipette solution. In Col-0 wild-type protoplasts, steady-state whole-cell current-voltage relationships were dominated by large inward currents, which were about four times higher than in *fex-5* mutant mesophyll protoplasts (**Figure 2 a-b**). Concurrently, the reversal potential of Col-0 whole-cell currents (average value at about +40 mV) was strongly shifted towards positive values compared to *fex-5* mutant cells (at about 0 mV) (**Figure 2c**).

**Figure 2:**
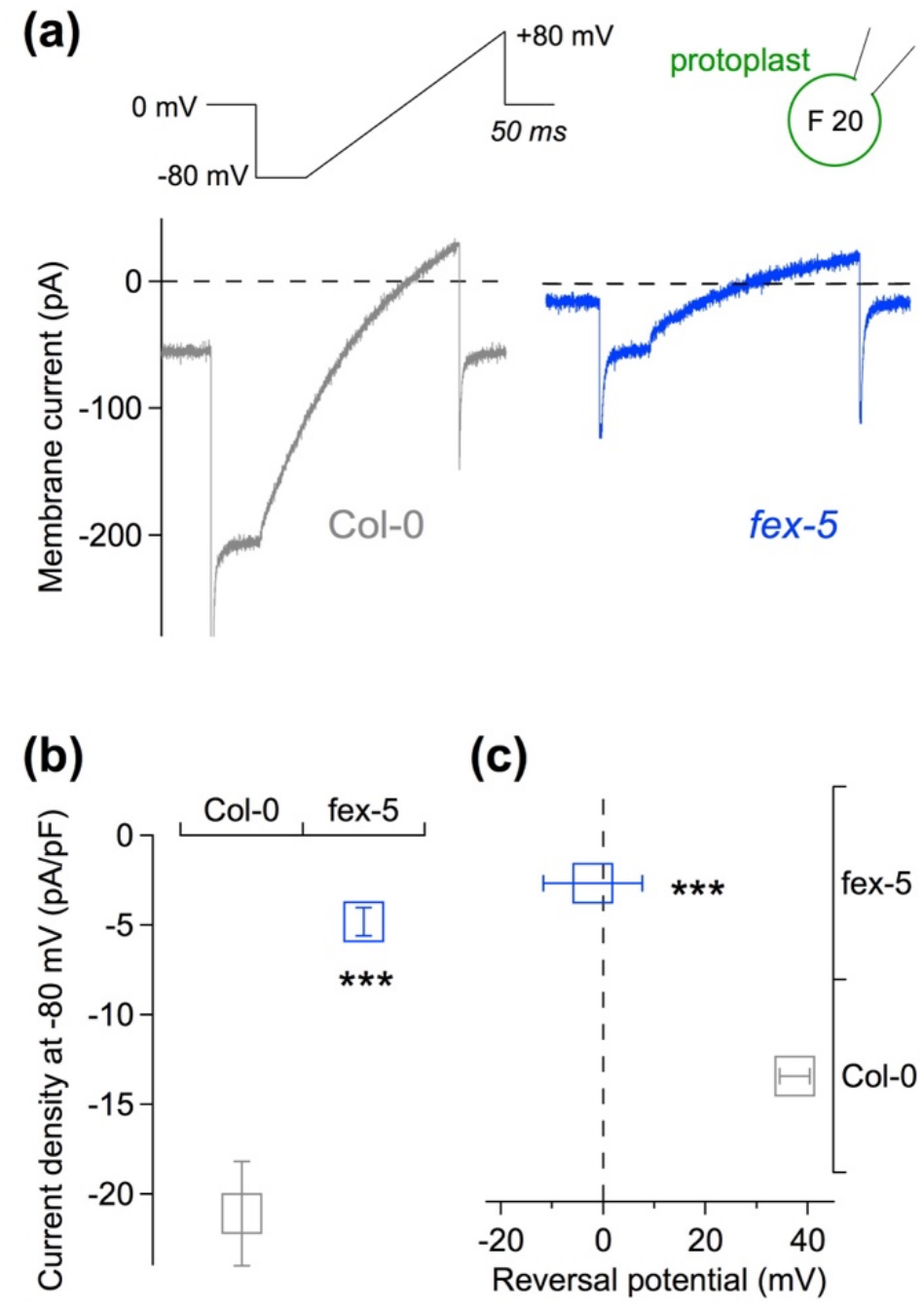
AtFEX mediates fluoride currents across the plasma membrane of Arabidopsis mesophyll protoplasts. **(a)** Steady-state whole-cell membrane currents recorded in mesophyll protoplasts isolated from Col-0 wild-type (*grey trace*) or *fex-5* plants (*blue trace*), after equilibration of the cytosol with pipette solution containing 20 mM K-fluoride. Currents were elicited using the voltage protocol shown on top (*x-axis*: time in ms; *y-axis*: voltage in mV). The zero current level is indicated by a dashed line. **(b)** Current density (in pA/pF) and **(c)** reversal voltage (in mV) of whole-cell membrane currents measured as in **(a)**. Data points represent the mean ± se of 11 Col-0 and 8 *fex-5* protoplasts. Statistical significance in **(b)** ***p = 5*10^-5^ (Mann-Whitney *U*-test), in **(c)** ***p = 5*10^-4^ (Mann-Whitney *U*-test).

Similar experiments were conducted in a heterologous expression system, in human embryonic kidney cells (cell line HEK293) transiently expressing *AtFEX* under the control of the strong cytomegalovirus CMV promoter. With 20 mM fluoride in the patch pipette, steady-state current-voltage relationships (after equilibration with the pipette solution) in *AtFEX*-expressing cells showed large inward currents, which further increased in experiments conducted with 100 mM fluoride in the patch pipette (**Supporting Information Fig. S1 b, c**) and which were absent in non-transfected control cells (**Supporting Information Fig. S1 a-c**). Also, the reversal potential of whole-cell currents in *AtFEX*-expressing cells was shifted towards positive values compared to control cells, at +15 mV with 20 mM fluoride (*versus* -30 mV in control cells; **Supporting Information Fig. S1 a-b, d**) and further to +60 mV with 100 mM fluoride (*versus* -20 mV in control cells; **Supporting Information Fig. S1 a-b, d**).

Large inward current amplitudes and positive reversal potential shifts are in agreement with the activation of a large out-of-the-cytosol-directed anion conductance. Collectively, these data further confirm that AtFEX is targeted to the PM and mediates fluoride efflux both in mesophyll protoplasts and in transfected HEK293 cells.

### AtFEX is responsible for novel vacuole-directed fluoride currents

Next, to investigate possible vacuolar fluoride transport activities, we conducted patch-clamp current recordings on intact vacuoles released from Arabidopsis mesophyll protoplasts. Whole-vacuole membrane currents were again recorded upon repeated stimulation with a voltage ramp protocol covering the voltage range between -80 and +80 mV (**Figure 3a**, *top*). When Col-0 wild-type vacuoles were transiently exposed to a bath solution containing 5 mM fluoride, inward currents were elicited predominantly at negative membrane potentials and returned to baseline levels upon fluoride washout (**Figure 3a**, *middle and bottom*). Control experiments employing voltage step protocols with 1-second voltage pulses showed no apparent time-dependence of activation for the fluoride-induced currents (**Supporting Information Fig. S2a**). Inward current activation was in full agreement with vacuole-directed anion fluxes. By contrast, fluoride-induced inward currents were virtually absent in vacuoles isolated from the *fex-4* and *fex-5* knockout lines (**Figure 3 b-c, e**).

**Figure 3:**
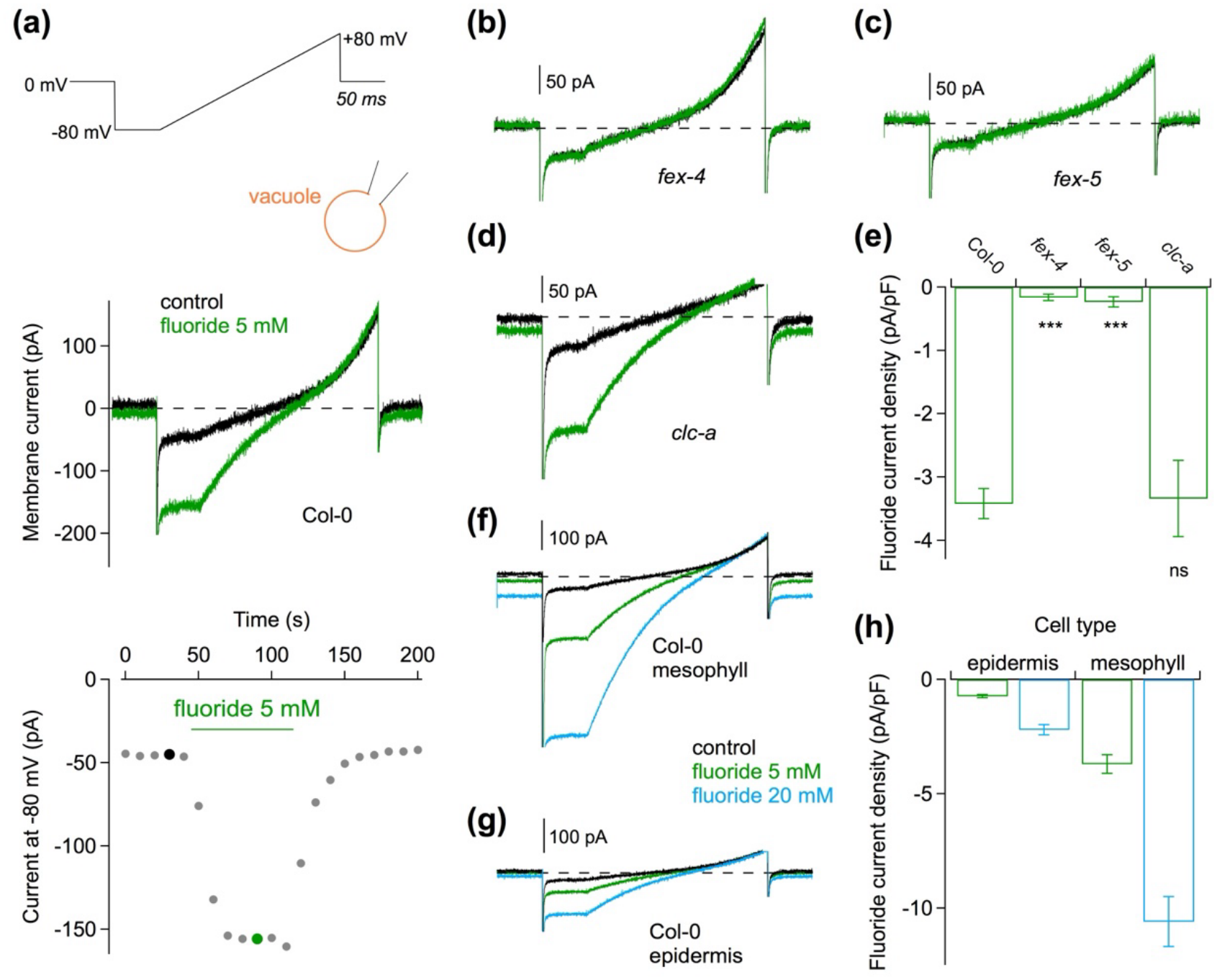
AtFEX mediates novel vacuolar fluoride currents. **(a)** Whole-vacuolar membrane currents (*middle panel*) and time course of current amplitudes at -80 mV (*bottom panel*) recorded in an Arabidopsis Col-0 vacuole, switching from control bath solution (*black trace*) to bath solution containing 5 mM fluoride (*green trace*) and back to control solution. Currents were elicited using the voltage ramp protocol shown on top (*x-axis*: time in ms; *y-axis*: V in mV). Voltage stimulation was applied every 10 s, current traces correspond to the indicated time points. The zero current level is indicated by a dashed line. **(b-d)** Whole-vacuolar membrane currents recorded in vacuoles isolated from *fex-4* (b), *fex-5* (c) and *clc-a* plants (d). Color code and scales are as in (a). **(e)** Summary plot of fluoride-induced current amplitudes (obtained by subtraction of background currents in control conditions) at -80 mV, determined from recordings as in (a-d) and normalized to the vacuolar membrane capacitance (in pA/pF), in vacuoles isolated from Col-0 (n = 18), *fex-4* (n = 9), *fex-5* (n = 11) and *clc-a* plants (n = 7). Statistical tests were performed *versus* Col-0: *fex-4* ***p = 2.3*10^-6^ (Mann-Whitney *U*-test), *fex-5* ***p = 4.4*10^-7^ (Mann-Whitney *U*-test), *clc-a* p = 0.904 (Student’s unpaired *t*-test), ns not significant. **(f, g)** Whole-vacuolar membrane currents recorded in a vacuole of mesophyllic (**f**) or epidermal origin (**g**), after switching from control bath solution (*black trace*) to bath solution containing 5 mM fluoride (*green trace*) or 20 mM fluoride (*blue trace*). Currents were elicited using the voltage ramp protocol shown in (a). Vertical scale bars indicate current amplitudes. (**h**) Summary plot of fluoride-induced current amplitudes (obtained by subtraction of background currents in control conditions) at -80 mV, determined from recordings as in (f, g) and normalized to the vacuolar membrane capacitance (in pA/pF), in vacuoles isolated from epidermis (n = 5) or mesophyll tissue (n = 6). Color code as in (f, g). Group data in (e) and (h) represent mean ± se.

The vacuolar anion conductance of mesophyll cells is dominated by the anion/ H^+^ exchanger CLC-a, which is known to transport both nitrate and chloride (De Angeli *et al*., 2006; Carpaneto *et al*., 2017), but as yet has not been probed for fluoride permeability. Inward current activation upon application of 5 mM fluoride to *clc-a* knockout vacuoles was indistinguishable from Col-0 vacuoles (**Figure 3 d-e**), arguing against a significant contribution of CLC-a to fluoride-induced currents. Together, these data indicate that vacuolar fluoride currents are exclusively mediated by the AtFEX protein.

Comparing vacuoles derived from mesophyll (**Figure 3f**) and lower epidermis of Col-0 leaves (**Figure 3g**) revealed large differences in the fluoride-induced current densities of the two cell types, reaching about 5-fold higher values in mesophyll vacuoles both at 5 mM and 20 mM fluoride (**Figure 3h**). These data suggest significant differences in vacuolar AtFEX abundance between cell types of the Arabidopsis leaf.

Beyond Arabidopsis, similar current-voltage relationships evoked by transient bath application of 5 mM or 20 mM fluoride were also observed in vacuoles isolated from parenchyma tissue of green tomato fruit (**Supporting Information Fig. S3**).

### AtFEX channels are highly fluoride-selective

To investigate the anion selectivity of AtFEX-mediated currents, we first recorded membrane currents in Col-0 vacuoles under conditions of symmetrical fluoride ([F^-^]_vac_ 50 mM/ [F^-^]_cyt_ 50 mM) and then successively replaced cytosolic fluoride with an equimolar concentration of glutamate, nitrate, chloride or iodide (**Figure 4a**). For every tested anion, the inward current component diminished strongly and the reversal potential of the current trace shifted towards negative values. The extent of this voltage shift was not significantly different for nitrate, chloride and iodide compared to the large impermeable glutamate (**Figure 4b**), suggesting that none of these anions is able to permeate. Minor differences between anions might be partly due to vacuolar background conductances, as evident in *fex-4* knockout vacuoles (**Figure 4b**). Notably however, these experiments demonstrated that AtFEX can mediate bi-directional fluoride transport: in the presence of a cytosol-directed fluoride gradient (absence of cytosolic fluoride), small outward currents became apparent in the narrow voltage range between the reversal potential (about -40 mV) and the activation threshold (about +40 mV) (**Figure 4a**), indicative of vacuolar fluoride moving towards the cytosol.

**Figure 4:**
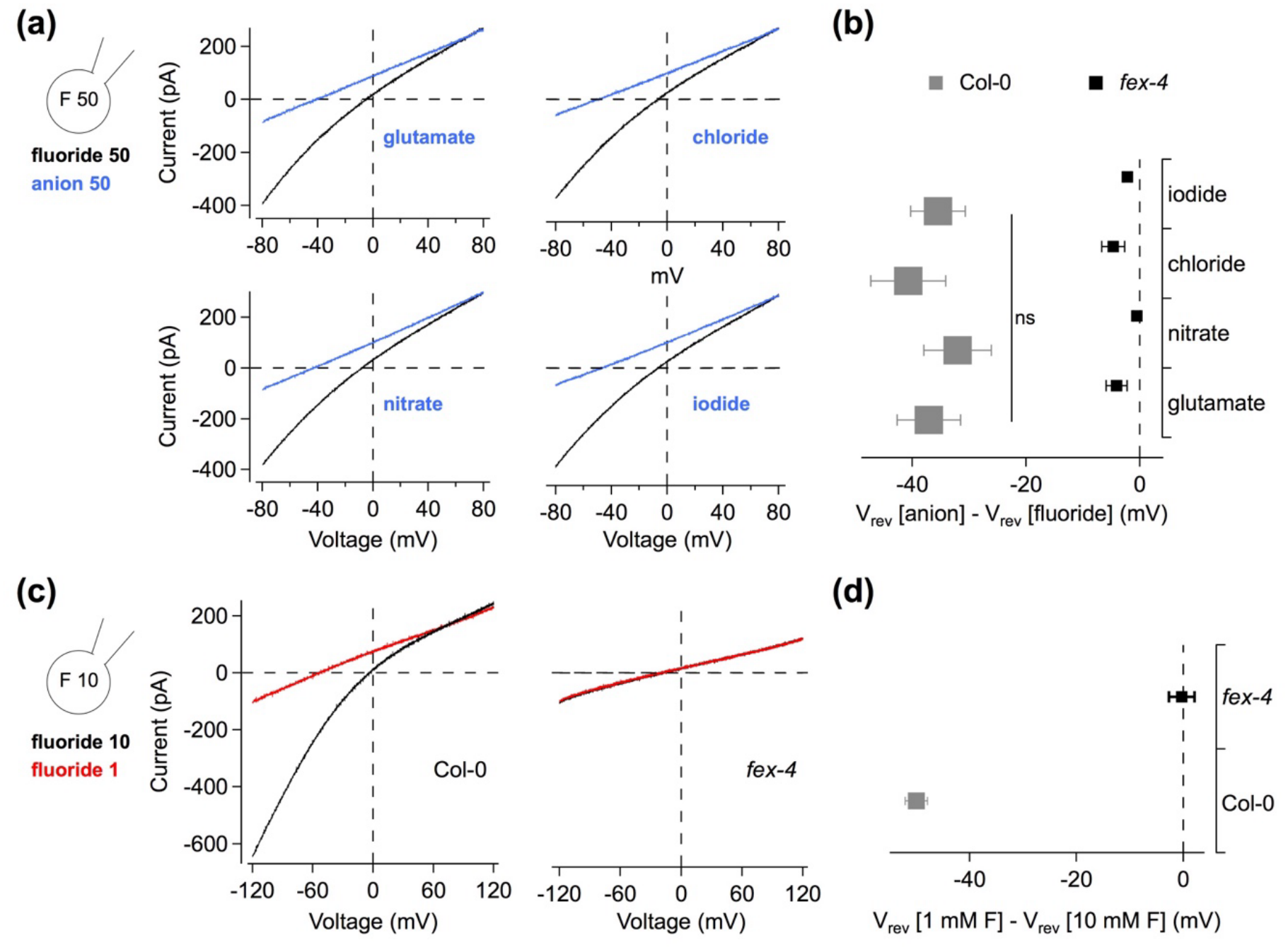
Vacuolar AtFEX currents are highly fluoride-selective. **(a)** Whole-vacuolar current-voltage relationships recorded in Arabidopsis Col-0 vacuoles, first under conditions of symmetrical fluoride (50 mM; *black trace*) and successively replacing cytosolic fluoride by the test anions glutamate, nitrate, chloride and iodide, respectively (each at 50 mM; *blue trace*). **(b)** Average values of the reversal voltage shifts (V_rev_ [anion] - V_rev_ [fluoride]) elicited by replacement of cytosolic fluoride with different test anions, as in (a), determined in recordings on Col-0 vacuoles (*grey squares*; n = 12-13) and *fex-4* vacuoles (*black squares*; n = 3). No statistical significance (ns) for Col-0 between different anions, p = 0.72 (One-way ANOVA). **(c)** Whole-vacuolar current-voltage relationships recorded in Arabidopsis Col-0 (*left*) or *fex-4* vacuoles (*right*), first under conditions of symmetrical fluoride (10 mM; *black trace*) and successively after reduction of the cytosolic fluoride concentration to 1 mM (*red trace*). **(d)** Average values of the reversal voltage shifts (V_rev_ [1 mM fluoride] - V_rev_ [10 mM fluoride]) elicited by reduction of the cytosolic fluoride concentration from 10 to 1 mM, as in (c), determined in recordings on Col-0 vacuoles (*grey square*; n = 4) and *fex-4* vacuoles (*black square*; n = 4).

We studied the fluoride permeability in more detail imposing a concentration gradient across the vacuolar membrane. Starting from conditions of symmetrical fluoride ([F^-^]_vac_ 10 mM / [F^-^]_cyt_ 10 mM), the fluoride concentration in the bath solution was lowered to 1 mM, which caused a pronounced decrease of the inward current component (**Figure 4c**). The resulting shift of the reversal potential of -50 ± 2 mV (**Figure 4d**) was close to the predicted Nernst potential for fluoride under these conditions (−59 mV), indicating a channel-like behavior for AtFEX. The voltage shift was absent in *fex-4* vacuoles (**Figure 4d**).

### Investigating modulatory agents of AtFEX channel activity

Recent studies suggested the channel activity of eukaryotic FEX proteins to be dynamically regulated by extra-cytosolic sodium ions, and less efficiently by potassium ions (Kang *et al*., 2025, 2026). Here, we probed the cation sensitivity of AtFEX by evaluating the amplitudes of fluoride-induced vacuolar currents in the presence of different cations (each at 100 mM) in the (extra-cytosolic) pipette solution, which was supplemented with 5 mM EGTA, in order to chelate endogenously stored vacuolar calcium. A first set of experiments was dedicated to the activity-neutral NMDG and the activity-suppressing lithium cation (Kang *et al*., 2025). Since, according to Kang *et al*. (2025), exchange of cations in the FEX binding pocket appeared to be slow (on an estimated tens-of-minutes-to-hour time scale), we repeatedly measured AtFEX current densities evoked by 5 mM fluoride in 20-minute intervals for up to 105 minutes. The first fluoride application was performed after 25 ± 3 minutes in the whole-vacuole configuration, after which background currents had stabilized and the vacuolar lumen, initially dominated by endogenous potassium and calcium cations, had completely equilibrated with the respective pipette solution. Notably, the prolonged luminal presence of either NMDG or lithium did not reduce fluoride current densities (**Supporting Information Fig. S4 a-c**). Likewise, absolute AtFEX current densities were not significantly different between the two conditions in the time window of 22 to 30 minutes passed in the whole-vacuole configuration (**Supporting Information Fig. S4 d**).

In further sets of experiments, we explored physiologically relevant cations (again each at 100 mM) and evaluated related AtFEX current densities within the time window between 24 and 28 minutes in the whole-vacuole configuration. NMDG served as a control in each series. Vacuoles are major calcium stores in plants, and precipitation as calcium fluoride within the vacuolar lumen may be a prime mechanism to store fluoride in a permanent manner. Thus, a built-in calcium-sensing function may make sense for AtFEX from a physiological point of view. We compared fluoride responses in the presence of NMDG plus 5 mM EGTA to the ones in the presence of 50 mM CaCl_2_ (without EGTA) in the pipette solution. Although the calcium-related values were slightly shifted towards higher current amplitudes, there was no significant difference between the two conditions (**Supporting Information Fig. S4d**). Likewise, measurements in the presence of potassium or sodium as the principal cation in the pipette solution were not significantly different from NMDG controls (**Supporting Information Fig. S4d**). This last set of experiments was performed with 1 mM vacuolar MgCl_2_ added to suppress large background currents at negative membrane potentials that tended to grow progressively after break-in, especially with luminal sodium. Collectively, these data strongly suggest that vacuolar AtFEX channel activity is insensitive to the luminal cation species, at least at the tested time scale.

Next, we tested if AtFEX activity may be sensitive to a series of selected chemical compounds, including known anion channel blockers, applied from the cytosolic side of the tonoplast. No effect on vacuolar fluoride currents (elicited by 20 mM KF) could be detected for 9-AC (applied at 500 µM), NFA (400 µM), mefenamic acid (200 µM), flufenamic acid (200 µM), DPC (400 µM), NPPB (100 µM), DTT (1 mM) and PAO (100 µM) (data not shown). By contrast, fluoride currents were strongly reduced by bath addition of 1 mM DIDS (**Figure 5a**, *left traces*; **Figure 5b**). Currents failed to recover after DIDS removal and even after prolonged washing with glutamate-based and KF-containing bath solutions (**Figure 5a**, *right traces*; **Figure 5 b, e**), indicating that DIDS inhibition of AtFEX-mediated currents was irreversible. Fitting the residual current amplitudes recorded at different DIDS concentrations with a Hill function yielded a half-maximal [DIDS] of 106 ± 20 μM, a Hill coefficient of 1.39 ± 0.10 and a residual fractional current at saturating [DIDS] of 0.26 ± 0.02 (**Figure 5c**). Application of the chemically related SITS (at 1 mM) also reduced fluoride currents, but less strongly than DIDS (**Figure 5 d-e**). Similar to DIDS however, also the current inhibition by SITS was irreversible (**Figure 5e**).

**Figure 5:**
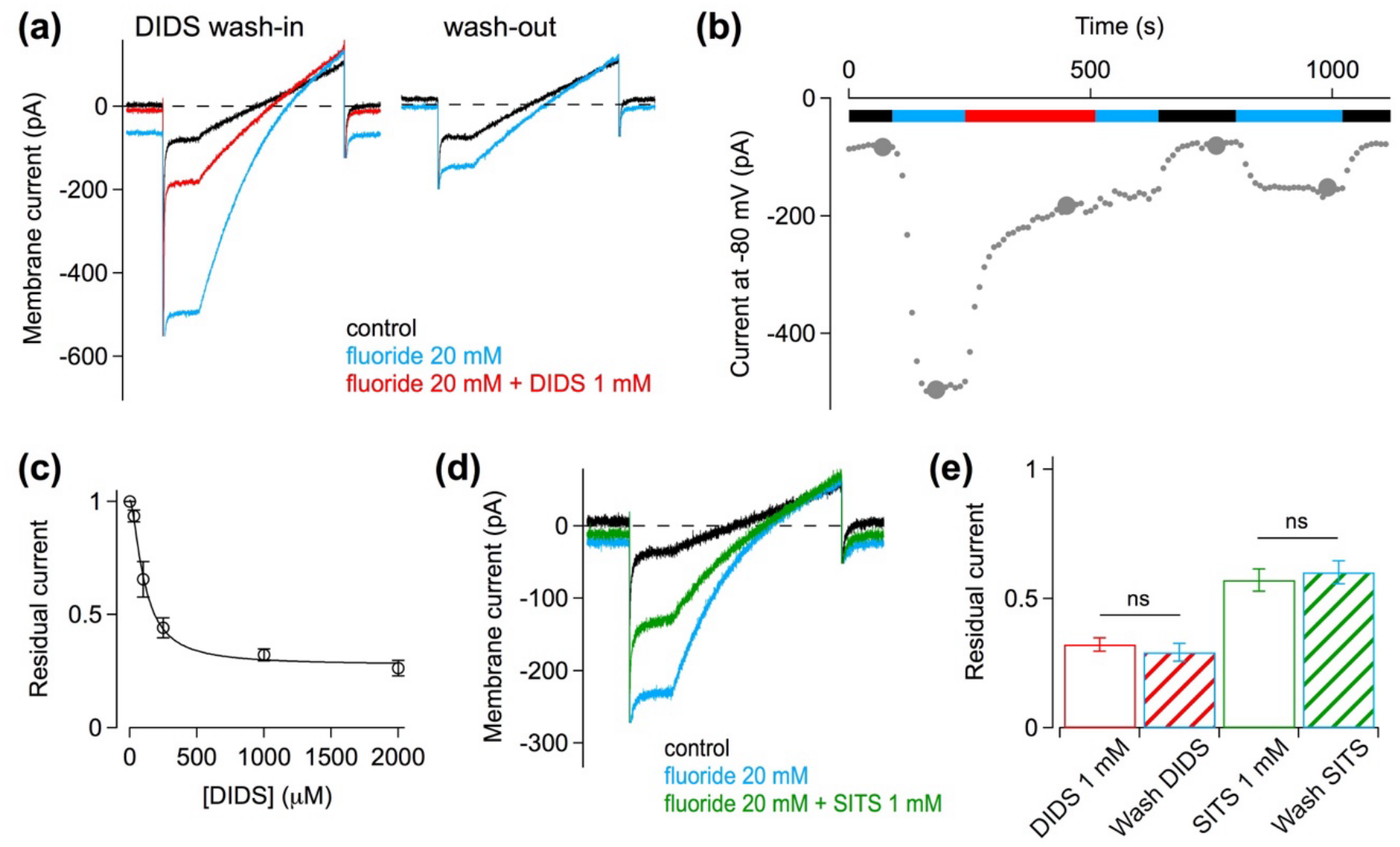
Vacuolar AtFEX currents are irreversibly inhibited by the anion channel blocker DIDS. **(a)** *Left traces*: Whole-vacuolar membrane currents recorded in an Arabidopsis Col-0 vacuole, switching from glutamate-based control bath solution (*black trace*) to bath solution containing 20 mM fluoride (*blue trace*) and further to bath solution containing 20 mM fluoride plus 1 mM DIDS (*red trace*). *Right traces*: After DIDS removal and prolonged perfusion, membrane currents were again recorded switching from control bath solution (*black trace*) to bath solution containing 20 mM fluoride (*blue trace*). Currents were elicited using the voltage ramp protocol shown in Figure 3a. **(b)** Time course of current amplitudes at -80 mV taken from the experiment shown in **(a)**. Color-coded horizontal bars indicate the presence of different bath solutions. Voltage stimulation was applied every 10 s, current traces in **(a)** correspond to the indicated time points (*large grey dots*). **(c)** DIDS dose dependence of inhibition. Residual AtFEX currents were obtained by normalization of current amplitudes to the value of fluoride-induced currents in the absence of DIDS at a test voltage of -80 mV. Data points represent the mean ± se of n = 3-10 independent recordings; fitting to a Hill function yielded K_0.5_ = 106 ± 20 μM, h = 1.39 ± 0.10 and I_res_ = 0.26 ± 0.02. **(d)** Whole-vacuolar membrane currents recorded in an Arabidopsis Col-0 vacuole, switching from glutamate-based control bath solution (*black trace*) to bath solution containing 20 mM fluoride (*blue trace*) and further to bath solution containing 20 mM fluoride plus 1 mM SITS (*green trace*). **(e)** Residual AtFEX current levels in response to bath application of 1 mM DIDS (*red bar*), 1 mM SITS (*green bar*) and after extensive wash-out of the respective inhibitors (*blue bars dashed either red or green*). Data represent the mean ± se of n = 8 (DIDS) and n = 4 (SITS) independent recordings. Statistical significance was tested using Student’s paired *t*-test: p = 0.25 (DIDS), p = 0.62 (SITS), ns not significant.

### The dependence of AtFEX activity on fluoride concentration and membrane voltage

Bath application of a series of fluoride concentrations between 1 and 100 mM to Col-0 mesophyll vacuoles lead to successively higher inward current amplitudes, without apparent signs of saturation (**Figure 6 a-b**; **Supporting information Fig. S2**). The same experiments performed on *fex-4* and *fex-5* mutant vacuoles showed very low current densities at 5 mM fluoride and only slightly higher values at 100 mM fluoride (**Figure 6b**). Dose-response analyses on normalized fluoride-induced Col-0 currents (**Figure 6c**; exact fit values are reported in the figure legend) confirmed channel-like AtFEX behavior, as the apparent half-maximal current was reached at extremely elevated fluoride concentrations (73 mM) and the relative maximum current level at saturating fluoride concentrations was about 13 times higher than the level recorded at 5 mM fluoride (which is already an unphysiologically high cytosolic concentration).

**Figure 6:**
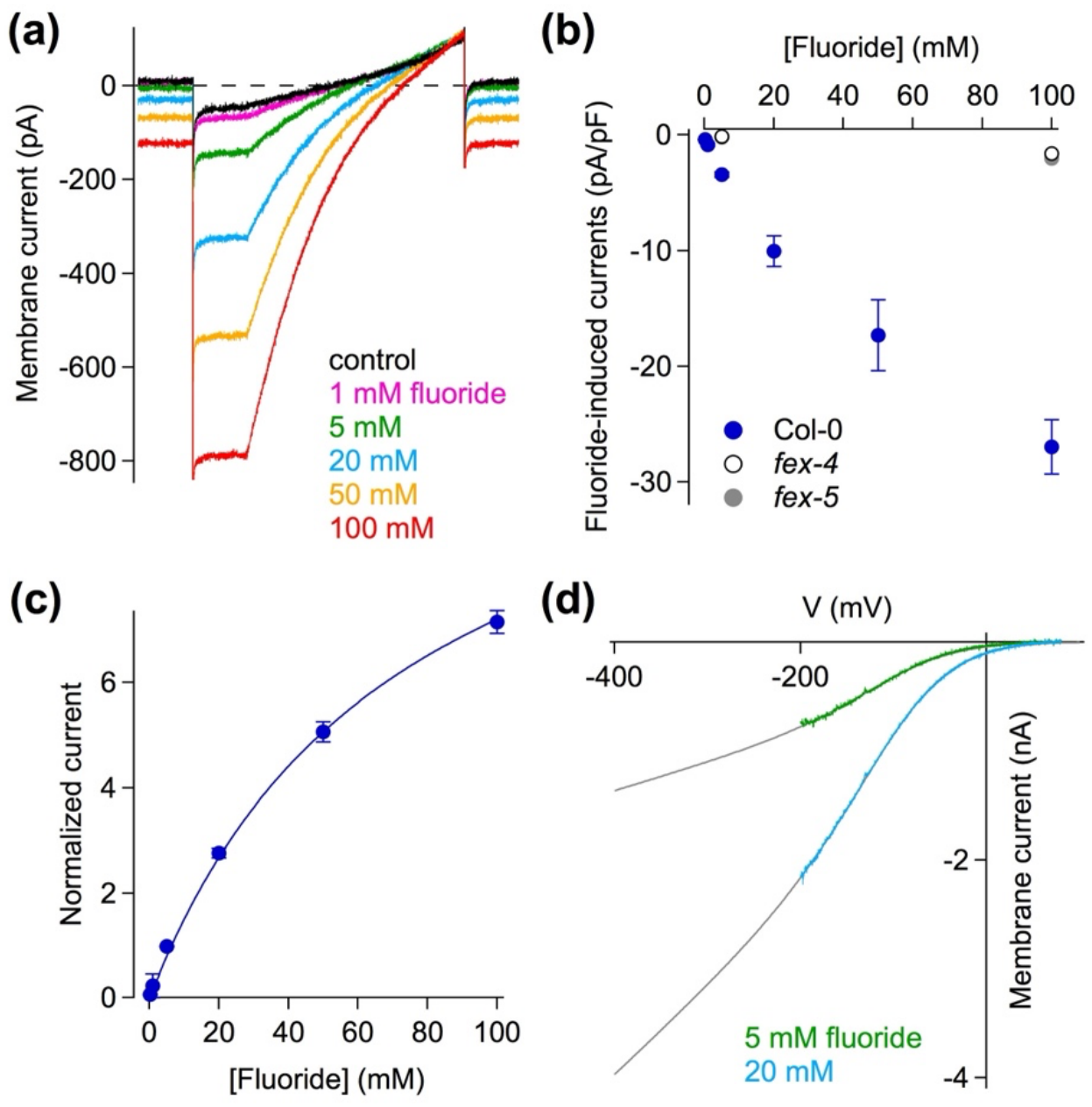
Concentration and voltage dependence of vacuolar AtFEX currents. **(a)** Whole-vacuolar membrane currents recorded in an Arabidopsis Col-0 vacuole, switching from control bath solution (*black trace*) to bath solutions containing increasing fluoride concentrations, ranging from 1 mM to 100 mM (*colored traces*). Currents were elicited using the voltage ramp protocol shown in Figure 3a. **(b)** Average fluoride-induced current amplitudes (in pA/pF) determined at different cytosolic fluoride concentrations, in Col-0 (n = 7 for 1 and 20 mM, n = 18 for 5 mM, n = 5 for 50 mM, n = 14 for 100 mM), *fex-4* (n = 9 for 5 and 100 mM), and *fex-5* vacuoles (n = 11 for 5 and 100 mM). **(c)** Plot of normalized fluoride-induced currents in Col-0 vacuoles (n = 7). For each individual vacuole, current amplitudes measured at different cytosolic fluoride concentrations were normalized to the value determined at 5 mM fluoride and subjected to a fit with the Michaelis-Menten function, resulting in K_0.5_ = 73 ± 3 mM, and I_max_ = 12.9 ± 0.5. **(d)** Whole-vacuolar current-voltage relationships recorded in Arabidopsis Col-0 vacuoles exposed to 5 mM (*blue trace*) and 20 mM fluoride (*green trace*), after subtraction of background currents recorded in control bath solution. The voltage range is -200 to +80 mV. Current traces were subjected to a global fit with an empirical function (see *Materials & Methods* section), grey lines represent the resulting fit extrapolated to an extended voltage range between -400 and +100 mV. Data in **(b)** and **(c)** represent mean ± se.

A particularly striking property of vacuolar AtFEX currents was their apparent voltage dependence, which was observed at all tested fluoride concentrations and under different working conditions (**Figures 3 and 4**). Current flow was generally absent at far-positive membrane potentials (more positive than about +40 mV) and increased progressively with negative-going potentials. To explore this property in more detail, we extended the negative voltage range from -80 down to -200 mV. Recordings of the respective currents evoked by the presence of 5 mM or 20 mM fluoride (**Figure 6d**) showed an almost linear current increase in the extended voltage range. For a biophysical description of AtFEX voltage dependence, net current traces related to 5 mM and 20 mM fluoride were subjected to a global fit with the empirical function

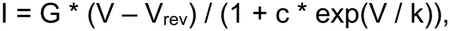

where G is the electrical conductance, V_rev_ the reversal potential, c represents a constant factor and k the slope factor.

The fitting curves are shown in **Figure 6d** on an extended voltage range down to -400 mV, and the values of the free parameters (for n = 3 recordings) were: c = 8.9 ± 0.2, k = 44.6 ± 0.9. According to the value of the slope factor k, a large 45-mV change in membrane potential was required to produce an e-fold change in fluoride current amplitudes, corresponding approximately to one electrical charge moving half-way across the membrane electrical field. These results suggest an exceptionally low voltage dependence of macroscopic AtFEX currents, compared to the slope factors of typical voltage-gated ion channels.

## DISCUSSION

*FEX* expression serves as a major fluoride defense mechanism in plants. Knockout mutations in the *AtFEX* gene rendered Arabidopsis plants hypersensitive to fluoride exposure (Song *et al*., 2020; Tausta *et al*., 2021)(this study). However, contrary to the common view, shaped by studies on single-celled organisms, of FEX proteins moving fluoride “out of the cell”, the situation appears to be more complex in multicellular organisms like plants. A major result of the present study was that AtFEX operates as a fluoride exporter both at the plasma membrane and at the tonoplast in Arabidopsis, which prompts us to redefine its function as moving fluoride “out of the cytosol”.

Dual operativity of AtFEX was demonstrated by patch-clamp electrophysiology. In recordings in the whole-cell configuration (with fluoride present in the pipette (intracellular) solution), endogenous fluoride efflux currents were recorded in Arabidopsis mesophyll protoplasts and also in transiently transfected HEK293 cells, indicating that the presence of plasma membrane localized AtFEX protein is necessary and sufficient for fluoride efflux activity. These experiments were technically equivalent to the ones performed by Smith *et al*. (2015) on baker’s yeast protoplasts. In these cells, localization studies suggested exclusive plasma membrane function for the two ScFEX homologs (Smith *et al*., 2015).

Notably, recordings on isolated Arabidopsis and tomato vacuoles revealed novel AtFEX-dependent fluoride currents also across the tonoplast. Released vacuoles expose their cytosolic membrane face towards the bath solution, bearing the technical advantage for whole-vacuole over whole-cell recordings that fluoride-induced net currents can easily be determined after subtraction of background currents recorded in the absence of fluoride. This circumstance enabled the quantitative characterization of AtFEX-dependent vacuolar fluoride currents in different genotypes and under a variety of experimental conditions.

In both protoplasts and vacuoles, well-resolved fluoride currents were recorded in the concentration range from 1 to 100 mM fluoride, with steadily increasing amplitudes, which fits well with the range previously used in baker’s yeast (Smith *et al*., 2015). The vacuolar AtFEX current density compared well with the estimated density for the combined FEX1/FEX2 plasma membrane currents in baker’s yeast (Smith *et al*., 2015). Based on the average current densities determined at 20 mM fluoride (and after subtracting the residual current level in *fex-5* mutant protoplasts), mesophyll AtFEX activity appeared to be about 60% higher at the plasma membrane than at the tonoplast. Between leaf cell types, there was a striking 4.5 to 5-fold difference of current densities between mesophyll and epidermal vacuoles. These data suggest unequal AtFEX partitioning between plasma membrane and tonoplast in the same cell type as well as differential usage of the vacuolar compartment for fluoride accumulation between leaf cell types. The lower tonoplast abundance in epidermal cells may possibly be related to their at least 10-fold lower vacuolar calcium accumulation compared to mesophyll cells (Conn *et al*., 2011; Gilliham *et al*., 2011), which might limit the vacuolar capacity for fluoride sequestration.

Vacuolar AtFEX currents were fully compatible with the properties of a highly fluoride-selective ion channel, as previously suggested by others (Smith *et al*., 2015; Kang *et al*., 2025). They showed near-Nernstian voltage shifts upon reduction of the fluoride concentration, while relative shifts for chloride, iodide and nitrate were undistinguishable compared to the large impermeable glutamate anion. Current amplitudes grew steadily with increasing fluoride concentrations reaching their apparent half saturation level at 73 mM fluoride. Among a series of known anion channel modifiers, solely the broad-spectrum channel blocker DIDS (and to a lower extent also the chemically related SITS) was able to inhibit AtFEX currents. Current inhibition occurred with medium-to-low affinity, similar to other anion channels (Picollo *et al*., 2004; Matulef *et al*., 2008; Sagheddu *et al*., 2010), and in an uncomplete and irreversible manner, which may indicate that the compound partially occludes the pore entrance at the cytosolic membrane face and fails to release the blockage even after washout of unbound DIDS.

Upon application of negative voltage steps, macroscopic AtFEX currents were elicited instantaneously and maintained their amplitudes for the entire length of 1-s voltage pulses, contrarily to FEX currents in baker’s yeast, which showed visible relaxation (Smith *et al*., 2015). A new and unexpected feature of AtFEX-mediated fluoride currents was their pronounced voltage dependence, which renders them active for fluoride extrusion at physiologically relevant (negative) membrane voltages, while their absence at positive ones prevents entry of external fluoride. The difference of the membrane voltages between plasma membrane (−150 to -200 mV) and tonoplast (0 to -50 mV) clearly makes PM-localized FEX channels by far more efficient in fluoride extrusion compared to tonoplast-localized ones. The mechanistic basis for this voltage dependence remains at present unknown. It may be due to a protein-intrinsic property, similar to classical voltage sensor domains whose movements in the electrical field favor or disfavor ion channel opening, or alternatively to a blocking mechanism which may suppress fluoride ion flow at positive membrane voltages, while being progressively relieved moving towards negative ones. Compared to canonical voltage-dependent cation channels employing voltage sensor domains, which present slope factors in the 4-to-25-mV range (Hille, 2001), our analysis of the vacuolar fluoride currents revealed an extraordinarily low voltage sensitivity (slope factor 45 mV). The absence of resolvable closures in single channel records suggests however that the AtFEX pore is constitutively open (Kang *et al*., 2025), without switching between discrete open and closed states. The second putative mechanism raises the critical question of the blocking agent. It appears unlikely that specific ions present in the recording solutions may be responsible, as we observed voltage-dependent behavior of AtFEX currents under different working conditions. According to recent studies (Kang *et al*., 2025, 2026), reconstituted FEX proteins from the yeast *Candida albicans* and the tea plant *Camellia sinensis* are functionally dependent on sodium binding to a specific motif located deep inside the channel complex at the interface of the two homologous four-TM-helix domains, yet solvent-accessible via an external vestibule. Thus, application of positive membrane voltages could displace the cation from its binding site, leading to a constriction of the fluoride permeation pathway and consequently to the shut-down of current flow. *Vice versa*, negative membrane voltages would aid channel activation by pulling the sodium ion into the binding niche. In this scenario, our hypothesized “blocking mechanism” would be based on the voltage-dependent removal of an activating agent. The movement of one single positive charge for a short distance within the membrane electrical field (the *gating charge* movement linked to channel activation) is expected to result in a low voltage sensitivity, which is in accordance with our results on the AtFEX voltage dependence. While this explanation seems plausible, a clear divergence exists between our data and the Kang *et al*. studies regarding the proposed cation exchangeability. At high vacuolar cation concentrations and after reasonably long time periods passed in the whole-vacuole configuration, we did not observe significant AtFEX current alterations (neither activating nor suppressing). These results may indicate that i) cation exchange under the *in vivo* conditions in the tonoplast is slower than anticipated from proteoliposome experiments, or that ii) there is no cation exchange, e.g. because the external vestibule may not be accessible under these conditions. We cannot distinguish between these possibilities at present. From a physiological point of view, the exchange - over large time scales - of the cation serving as gating particle for channel activation (sodium or potassium) for an alternative cation that does not support this function (lithium) does not appear to be strictly necessary for an ion channel whose primary function is to constitutively remove excess fluoride from the cytosol. Thanks to their voltage dependence, AtFEX channels are active in the physiological range of membrane voltages of both plasma membrane and tonoplast and poised for fluoride extrusion out of the cytosol, while preventing fluoride entry at positive voltages.

The identification of a vacuolar fluoride channel lends strong support to the idea of vacuoles serving as terminal sequestration sites for excess fluoride, similar to other harmful ions (e.g. sodium and heavy metals) (Martinoia, 2018). Clearly, at the luminal side of the tonoplast fluoride must be efficiently immobilized by precipitation as insoluble CaF_2_ (or equivalent) complexes, to prevent futile cycling due to its passive re-entry into the cytosol as membrane-permeable HF (Ji *et al*., 2014), which is formed in the weakly acidic conditions of the vacuole. The presence of two fluoride export pathways within the same cell raises the question which putative signaling pathways may be in place to coordinate *FEX* gene expression, FEX protein distribution and the vacuolar fluoride storage capacities, at multiple levels ranging from single cells to tissues and organs. Future studies will therefore address the mechanisms of dual FEX targeting and dissect the relative contributions of FEX channel populations at the plasma membrane and tonoplast in the context of whole-plant fluoride tolerance.

## ACKNOWLEDGEMENTS

The authors are grateful to Susan Tausta (Yale University, New Haven, USA) for fruitful scientific discussions and for providing *FEX* plasmid DNA and *fex-4* seeds, to Armando Carpaneto (University of Genoa, Italy) for valuable support, to Francesca Quartino (IBF-CNR) for technical assistance and to Angelo Carnevale Miacca for assistance in patch-clamp experiments.

## AUTHOR CONTRIBUTIONS

JSS and EP designed the research. AG, AB, CP, TPV and JSS performed the research. AG, AB, CP, EP and JSS analyzed and interpreted the data. JSS wrote the manuscript. All coauthors revised the manuscript.

## DATA AVAILABILITY

Data will be made available upon request.

## REFERENCES

Alonso JM, Stepanova AN, Leisse TJ, Kim CJ, Chen H, Shinn P, Stevenson DK, Zimmerman J, Barajas P, Cheuk R, et al. 2003. Genome-Wide Insertional Mutagenesis of *Arabidopsis thaliana*. Science 301: 653–657.

Banerjee A, Roychoudhury A. 2019. Fluorine: a biohazardous agent for plants and phytoremediation strategies for its removal from the environment. Biologia plantarum 63: 104–112.

Berbasova T, Nallur S, Sells T, Smith KD, Gordon PB, Tausta SL, Strobel SA. 2017. Fluoride export (FEX) proteins from fungi, plants and animals are ‘single barreled’ channels containing one functional and one vestigial ion pore (B Sokolowski, Ed.). PLOS ONE 12: e0177096.

Carpaneto A, Boccaccio A, Lagostena L, Di Zanni E, Scholz-Starke J. 2017. The signaling lipid phosphatidylinositol-3,5-bisphosphate targets plant CLC-a anion/H+ exchange activity. The EMBO Reports 18: 1100–1107.

Conn SJ, Gilliham M, Athman A, Schreiber AW, Baumann U, Moller I, Cheng N-H, Stancombe MA, Hirschi KD, Webb AAR, et al. 2011. Cell-Specific Vacuolar Calcium Storage Mediated by *CAX1* Regulates Apoplastic Calcium Concentration, Gas Exchange, and Plant Productivity in *Arabidopsis*. The Plant Cell 23: 240–257.

De Angeli A, Monachello D, Ephritikhine G, Frachisse JM, Thomine S, Gambale F, Barbier-Brygoo H. 2006. The nitrate/proton antiporter AtCLCa mediates nitrate accumulation in plant vacuoles. Nature 442: 939–942.

Gao H, Zhao Q, Zhang X, Wan X, Mao J. 2014. Localization of Fluoride and Aluminum in Subcellular Fractions of Tea Leaves and Roots. Journal of Agricultural and Food Chemistry 62: 2313–2319.

Gilliham M, Athman A, Tyerman SD, Conn SJ. 2011. Cell-specific compartmentation of mineral nutrients is an essential mechanism for optimal plant productivity— another role for *TPC1* ? Plant Signaling & Behavior 6: 1656–1661.

Hille B. 2001. Ion channels of excitable membranes. Sunderland, Mass: Sinauer.

Ji C, Stockbridge RB, Miller C. 2014. Bacterial fluoride resistance, Fluc channels, and the weak acid accumulation effect. Journal of General Physiology 144: 257–261.

Jurman ME, Boland LM, Liu Y, Yellen G. 1994. Visual identification of individual transfected cells for electrophysiology using antibody-coated beads. BioTechniques 17: 876–881.

Kang C-Y, An M, Heidari S, Torabifard H, Ohi MD, Stockbridge RB. 2025. The molecular mechanism of fluoride export by the eukaryotic fluoride channel FEX. Nature Communications 17: 589.

Kang C-Y, Heidari S, Kolb S, An M, Ohi MD, Torabifard H, Stockbridge RB. 2026. Monovalent cations differentially regulate the activity of eukaryotic fluoride channels and impact fluoride resistance (R Dutzler, Ed.). PLOS Biology 24: e3004008.

Last NB, Kolmakova-Partensky L, Shane T, Miller C. 2016. Mechanistic signs of double-barreled structure in a fluoride ion channel. eLife 5: e18767.

Li S, Smith KD, Davis JH, Gordon PB, Breaker RR, Strobel SA. 2013. Eukaryotic resistance to fluoride toxicity mediated by a widespread family of fluoride export proteins. Proceedings of the National Academy of Sciences 110: 19018–19023.

Martinoia E. 2018. Vacuolar Transporters – Companions on a Longtime Journey. Plant Physiology 176: 1384–1407.

Matulef K, Howery AE, Tan L, Kobertz WR, Du Bois J, Maduke M. 2008. Discovery of Potent CLC Chloride Channel Inhibitors. ACS Chemical Biology 3: 419–428.

Peiter E, Montanini B, Gobert A, Pedas P, Husted S, Maathuis FJM, Blaudez D, Chalot M, Sanders D. 2007. A secretory pathway-localized cation diffusion facilitator confers plant manganese tolerance. Proceedings of the National Academy of Sciences 104: 8532–8537.

Picollo A, Liantonio A, Didonna MP, Elia L, Camerino DC, Pusch M. 2004. Molecular determinants of differential pore blocking of kidney CLC-K chloride channels. The EMBO Reports 5: 584–589.

Sagheddu C, Boccaccio A, Dibattista M, Montani G, Tirindelli R, Menini A. 2010. Calcium concentration jumps reveal dynamic ion selectivity of calcium-activated chloride currents in mouse olfactory sensory neurons and TMEM16b-transfected HEK 293T cells: Dynamic ion selectivity in olfactory Ca^2+^ -activated Cl^−^ currents. The Journal of Physiology 588: 4189–4204.

Smith KD, Gordon PB, Rivetta A, Allen KE, Berbasova T, Slayman C, Strobel SA. 2015. Yeast Fex1p Is a Constitutively Expressed Fluoride Channel with Functional Asymmetry of Its Two Homologous Domains. Journal of Biological Chemistry 290: 19874–19887.

Song J, Hou C, Guo J, Niu Q, Wang X, Ren Z, Zhang Q, Feng C, Liu L, Tian W, et al. 2020. Two New Members of CsFEXs Couple Proton Gradients to Export Fluoride and Participate in Reducing Fluoride Accumulation in Low-Fluoride Tea Cultivars. Journal of Agricultural and Food Chemistry 68: 8568–8579.

Stockbridge RB, Kolmakova-Partensky L, Shane T, Koide A, Koide S, Miller C, Newstead S. 2015. Crystal structures of a double-barrelled fluoride ion channel. Nature 525: 548–551.

Stockbridge RB, Lim H-H, Otten R, Williams C, Shane T, Weinberg Z, Miller C. 2012. Fluoride resistance and transport by riboswitch-controlled CLC antiporters. Proceedings of the National Academy of Sciences 109: 15289–15294.

Stockbridge RB, Robertson JL, Kolmakova-Partensky L, Miller C. 2013. A family of fluoride-specific ion channels with dual-topology architecture. eLife 2: e01084.

Tausta SL, Berbasova T, Peverelli M, Strobel SA. 2021. The fluoride transporter FLUORIDE EXPORTER (FEX) is the major mechanism of tolerance to fluoride toxicity in plants1. Plant Physiology 186: 1143–1158.

Tausta SL, Fontaine K, Hillmer AT, Strobel SA. 2024. Fluoride transport in Arabidopsis thaliana plants is impaired in Fluoride EXporter (FEX) mutants. Plant Molecular Biology 114: 17.

Vu T-KH, Hung DT, Wheaton VI, Coughlin SR. 1991. Molecular cloning of a functional thrombin receptor reveals a novel proteolytic mechanism of receptor activation. Cell 64: 1057–1068.

Weinstein LH, Davison A. 2004. Fluorides in the environment: effects on plants and animals. Wallingford: CABI.

Xie ZM, Ye ZH, Wong MH. 2001. Distribution characteristics of fluoride and aluminum in soil profiles of an abandoned tea plantation and their uptake by six woody species. Environment International 26: 341–346.

Zhu J, Xing A, Wu Z, Tao J, Ma Y, Wen B, Zhu X, Fang W, Wang Y. 2019. *CsFEX* , a Fluoride Export Protein Gene from *Camellia sinensis* , Alleviates Fluoride Toxicity in Transgenic *Escherichia coli* and *Arabidopsis thaliana*. Journal of Agricultural and Food Chemistry 67: 5997–6006.

