## Supporting Information for "Fluoride Exporter (FEX) is a fluoride-selective ion channel operating at both plasma membrane and tonoplast in Arabidopsis thaliana"


The following Supporting Information is available for this article:

**Figure S1: Fluoride currents elicited by heterologous *AtFEX* expression in HEK293 cells.**

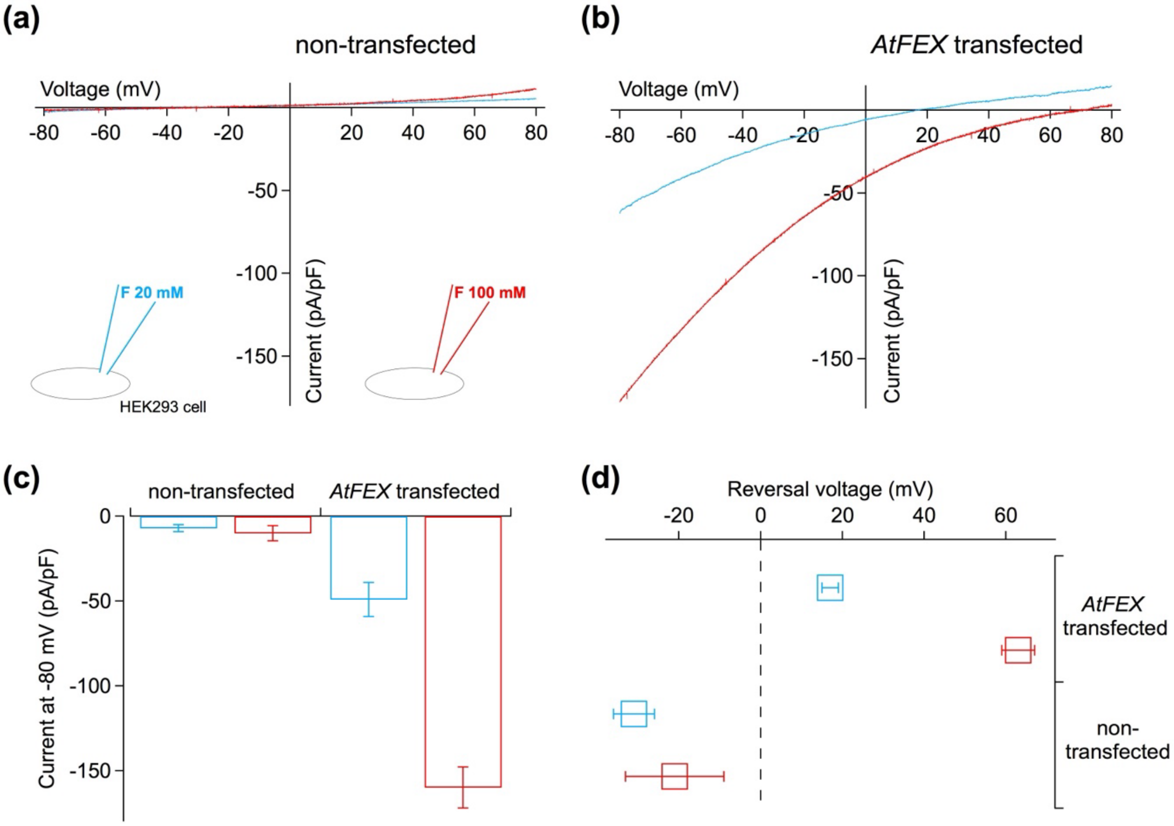



(**a, b**) Steady-state whole-cell current-voltage relationships recorded in non-transfected (**a**) or *AtFEX*-transfected HEK293 cells (**b**), after equilibration of the cytosol with pipette solutions containing 20 mM (*blue trace*) or 100 mM fluoride (*red trace*). Currents were elicited using a voltage ramp protocol ranging from -80 to +80 mV (Figure 2a).

(**c**) Current density determined at -80 mV (in pA/pF) and (**d**) reversal voltage (in mV) of whole-cell membrane currents measured in non-transfected and *AtFEX*-transfected HEK293 cells (color code as in **a, b)**. Data points represent the mean ± se of 13 non-transfected cells and 18 *AtFEX*-transfected cells at 20 mM fluoride, 4 non-transfected cells and 8 *AtFEX*-transfected cells at 100 mM fluoride.

### Figure S2: Vacuolar AtFEX currents lack time-dependence of activation.

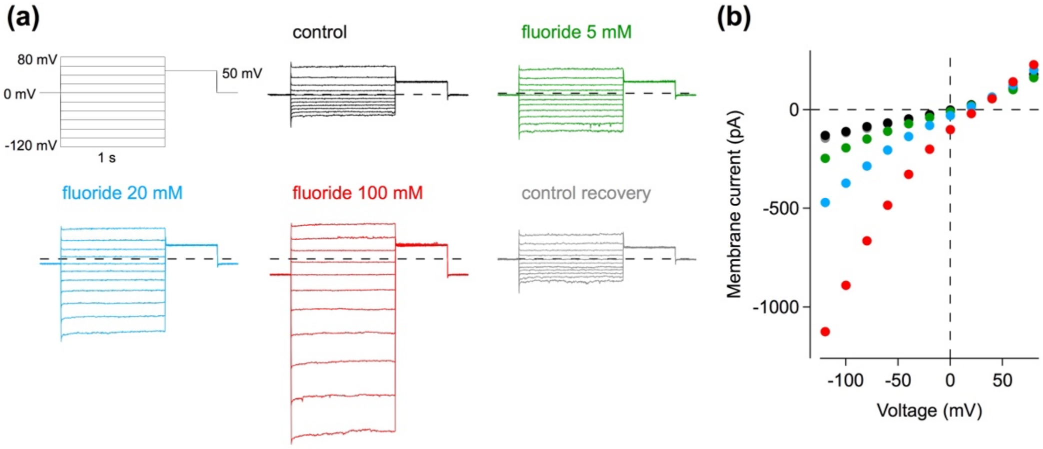



**(a)** Representative families of whole-vacuolar membrane currents recorded in an Arabidopsis Col-0 vacuole in response to a voltage step protocol (*upper left panel*), switching successively from control bath solution (*black traces*) to bath solutions containing 5 mM fluoride (*blue traces*), 20 mM fluoride (*green traces*), 100 mM fluoride (*red traces*) and back to control solution (*grey traces*). The voltage protocol consisted of 1-s voltage steps to test potentials ranging from +80 to -120 mV, followed by a tail potential step to +50 mV.

**(b)** Current-voltage relationships of the recordings shown in (a). Color code as in (a).

**Figure S3: Cytosolic fluoride application evokes inward currents in tomato fruit vacuoles.**

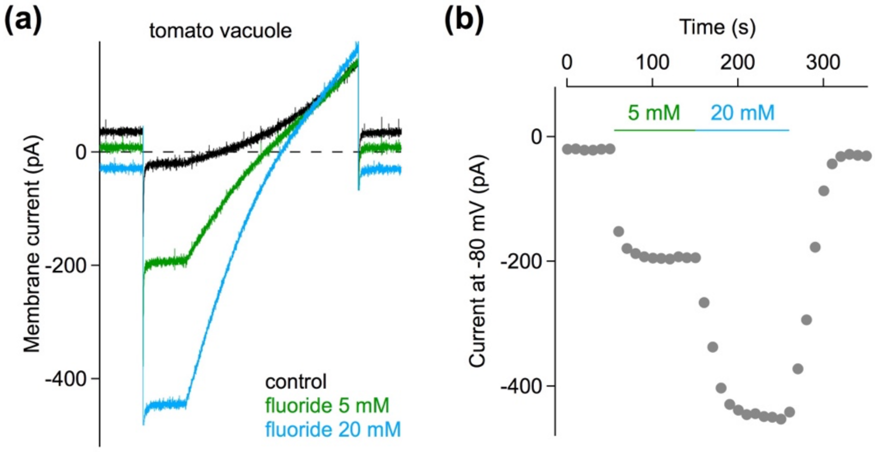


**(a)** Whole-vacuolar membrane currents and

(**b**) time course of current amplitudes at -80 mV recorded in a vacuole isolated from green tomato fruit, switching from control bath solution (*black trace*) to bath solution containing 5 mM fluoride (*green trace*), then to 20 mM fluoride (*blue trace*) and back to control solution. Currents were elicited using the voltage ramp protocol shown in Figure 3a. Voltage stimulation was applied every 10 s. The zero current level is indicated by a dashed line.

**Figure S4: Vacuolar AtFEX currents are insensitive towards the luminal cation species.**

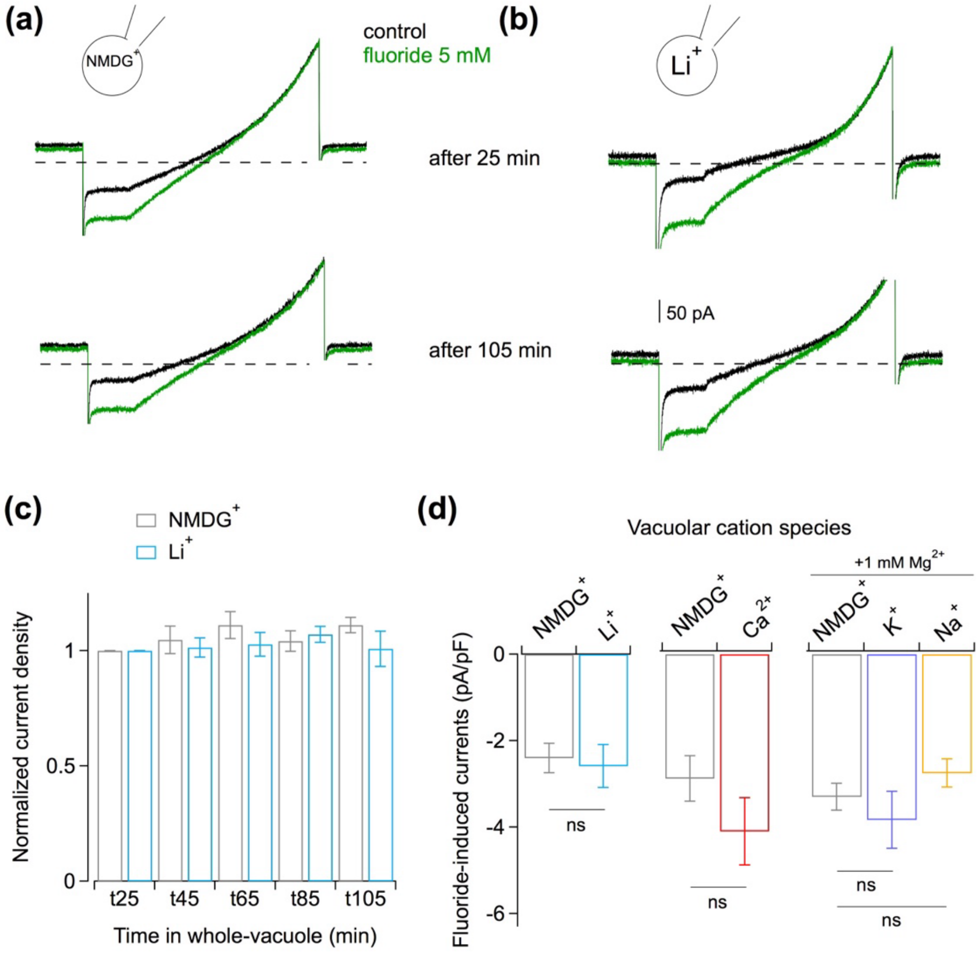



(**a, b**) Whole-vacuolar membrane currents recorded in Arabidopsis Col-0 vacuoles, switching from control bath solution (*black trace*) to bath solution containing 5 mM fluoride (*green trace*), with pipette solutions containing 95 mM NMDG-Cl (**a**) or 100 mM LiCl (**b**), measured after 25 minutes (*upper traces*) and after 105 minutes passed in the whole-vacuole configuration (*lower traces*). Currents were elicited using the voltage ramp protocol shown in Figure 3a.

(**c**) Time course of whole-vacuolar current amplitudes in response to 5 mM fluoride, with pipette solutions containing 95 mM NMDG-Cl (n = 4) or 100 mM LiCl (n = 5), as in (a, b). Fluoride-induced current densities (in pA/pF at V = -80 mV) recorded in individual vacuoles during different time windows in the whole-vacuole configuration were normalized to the value determined at 25 minutes. The time window t25 thereby indicates approximately 25 $\pm$ 3 minutes, t45 45 $\pm$ 3 minutes, t65 65 $\pm$ 3 minutes, t85 85 $\pm$ 3 minutes and t105 105 $\pm$ 3 minutes.

(**d**) Summary plot of fluoride-induced current densities at -80 mV, determined from recordings as in (a, b)**,** with pipette solutions containing 95 mM NMDG (n = 4; average 23 $\pm$ 1 minutes in whole-vacuole) or 100 mM LiCl (n = 5; 24 $\pm$ 1 minutes) in the lithium series; 95 mM NMDG (n

= 11; average 28 ± 4 minutes) or 50 mM $CaCl_2$ (n = 11; 24 ± 1 minutes) in the calcium series; 95 mM NMDG + 1 mM $MgCl_2$ (n = 8; 24 ± 2 minutes), 100 mM KCl + 1 mM $MgCl_2$ (n = 9; 27 ± 2 minutes), or 100 mM NaCl + 1 mM $MgCl_2$ (n = 8; 27 ± 4 minutes) in the potassium/ sodium series. Data points represent mean ± se. Statistical significance was tested using Student’s paired *t*-test: lithium *versus* NMDG $p = 0.77$, calcium *versus* NMDG $p = 0.20$, potassium *versus* NMDG $p = 0.50$, sodium *versus* NMDG $p = 0.24$, ns not significant.

### Supporting Information Table S1: Primers used in this study

| Name | Sequence | Purpose |
| --- | --- | --- |
| T-DNA fex5_F | TTCGAACTCAGCACTTCCAC | genotyping |
| T-DNA fex5_R | CACCAATTGCAACAGCCGTG | genotyping |
| SALK_LB | TGGTTCACGTAGTGGGCCATCG | genotyping |
| $(dN)_6$ | NNNNNN | RT |
| ACTIN2_F | TTCTCTCCTTGTACGCCAGTGG | RT-PCR |
| ACTIN2_R | AACGATTCCTGGACCTGCCTCATC | RT-PCR |
| FEX_F | TCCTTGGAGTACATATCATGCCT | RT-PCR |
| FEX_R | AGCCTCGCTTGTTCCTTTGT | RT-PCR |
| FEX-5Eco | CTAGGAATTCTATGGATACGGGTCAAAGCAGC | HEK293 expression |
| FEX-3Eco | CTAGGAATTCCTAACTGAATCCTATTACCCAGACAG | HEK293 expression |
